# Dimensionality Reduction and Feature Selection can Improve Genomic Prediction in Elite Soybean Germplasm

**DOI:** 10.64898/2026.12.05.771249

**Authors:** Shizhe Liang, Venu D. Vemuru, Khaled Rasheed, Tianming Liu, Beiwen Li, Zenglu Li

## Abstract

Genomic prediction has become a powerful tool for genetic improvement in both plant and animal breeding, particularly for complex quantitative traits. While recent studies have incorporated advanced computation methods such as machine learning into genomic prediction frameworks, the role of dimensionality reduction and feature selection, both being feature engineering techniques from machine learning literature, remains relatively underexplored. With dimensionality reduction and feature selection, overfitting induced by high dimensionality can be mitigated, thereby improving prediction performance on unseen test data. In this study, we systematically evaluated a pipeline that combines an initial feature engineering step with downstream genomic prediction. Our experiments were conducted on 1,512 elite soybean breeding lines with yield data collected from 2015 to 2024 by the University of Georgia soybean breeding program. We demonstrated that adding the initial dimensionality reduction and feature selection step can improve prediction performance over direct genomic prediction. We also compared our pipeline with the least absolute shrinkage and selection operator (LASSO), a classical method with embedded feature selection capability, and demonstrated the advantages of our approach. The results demonstrate that dimensionality reduction and feature selection can substantially improve soybean genomic prediction for elite soybean breeding lines. These findings suggest that feature engineering deserves greater attention in soybean genomic prediction pipelines and warrant evaluation in other crops and populations. By adopting modern machine learning terminology and standardized pipeline development practices, we further aim for this study to serve as a bridge, attracting researchers from the computational sciences to genomic prediction research.

## 1 Introduction

Plant breeding plays an essential role in improving crop yields and nutritional quality for agricultural production and farmers’ profitability. However, plant breeding is a lengthy and resource-intensive process. For the self-pollinated crops such as soybean, it typically involves selecting parental plants with desirable traits, making crosses, advancing the progeny derived from these cross combinations over multiple generations, and evaluating them for yield and other agronomic traits across multiple locations and years in order to develop new varieties (Miller et al., 2023a). This process can take many years, as plant breeders must evaluate traits and conduct rigorous yield trails at multiple environments to ensure the new varieties perform well in the targeted environments. Therefore, improving selection efficiency and shortening breeding cycles to accelerate genetic gain is critical in plant breeding process.

The agronomic and economic value of soybean (Glycine max) is largely determined by complex quantitative traits such as yield and seed composition. These traits are typically controlled by a large number of genes with small individual effects (Bernardo, 2008), limiting the effectiveness of traditional marker-assisted selection (MAS) (Melchinger et al., 1668; Bernardo, 2008). To address this challenge, genomic selection (GS) has emerged as a more powerful approach. GS leverages the genome-wide marker data to predict the genetic potential of individuals, allowing more accurate and efficient selection of polygenic traits.

As the core of genomic selection (GS) lies the methodology of genomic prediction (GP), GP leverages genotype-phenotype association data from a set of past plant materials, the training set (TS), to learn an association rule between the phenotypic values of the plants and their genetics. This learned rule is then used to estimate the genetic values of new plant materials in the prediction set (PS), for which phenotypic data are unavailable. Beyond its central role in GS, GP also underpins optimal cross combination selection, a key strategy in modern plant breeding aimed at identifying parental combinations that maximize genetic gain (Miller et al., 2023a).

GP algorithms can be broadly categorized into classical regression models and machine learning (ML)-based models. ML-based models can be further subdivided into statistical ML methods and deep learning (DL) methods. The relationships among these categories are illustrated in Fig. 1a. Classical regression models include the family of best linear unbiased prediction (BLUP) models such as ridge regression BLUP (rrBLUP) (Whittaker et al., 2000; Endelman, 2011), least absolute shrinkage and selection operator (LASSO) (Tibshirani, 1666), genomic BLUP (GBLUP) (VanRaden, 2008), extended genomic BLUP (EGBLUP) (Akdemir and Godfrey, 2015), as well as Bayesian approaches like Bayesian B (BayesB) (Meuwissen et al., 2001). Habier et al. (2007) proved that rrBLUP and GBLUP are mathematically equivalent, though they are usually referred to as two models. Classical regression models remain among the most widely used and trusted tools in the GP community due to their robustness, interpretability, and ease of implementation.

**Figure 1.**
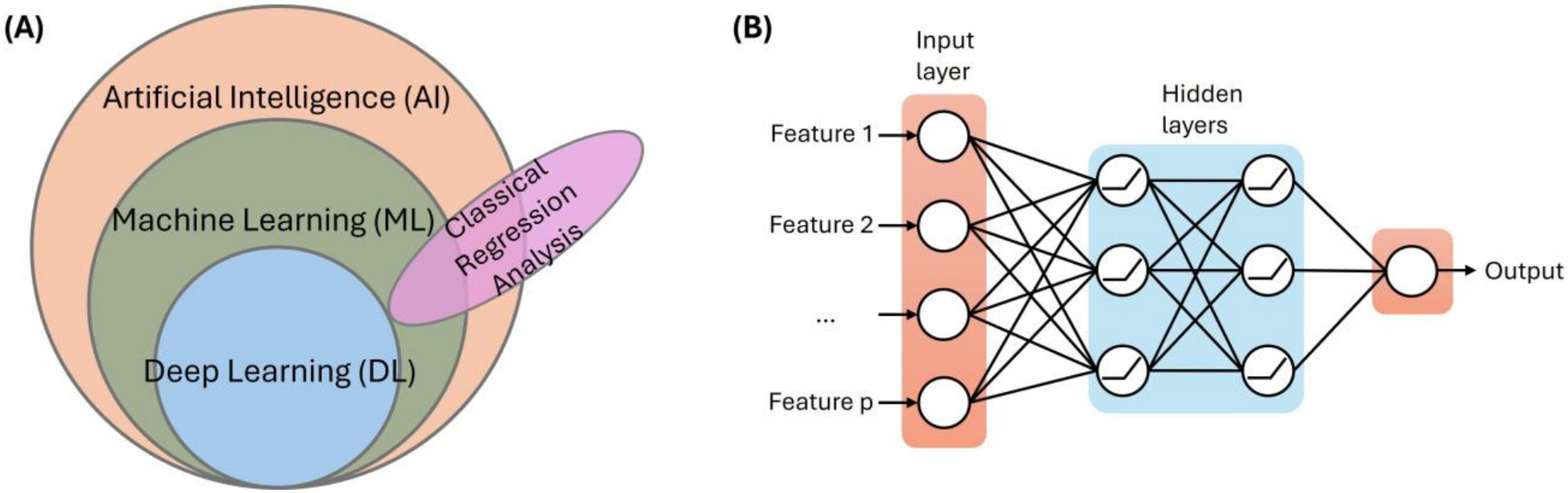
(A) The landscape of Artificial Intelligence (AI). (B) A multi-layer perceptron (MLP) with an input layer with *p* neurons, two hidden layers with three neurons each, and an output layer with a single neuron.

Statistical ML models include support vector machine (Vapnik et al., 1666; Drucker et al., 1666), ensemble methods like random forest (Breiman, 2001) and boosting methods like gradient boosting machine (Friedman, 2001, 2002). Empirical studies in animal and plant breeding have shown that statistical ML models generally achieve comparable, and sometimes slightly improved, prediction performance over classical regression models (Heslot et al., 2012; Gonzalez-Recio et al., 2014; Lourenco et al., 2024).

Deep learning (DL) represents the latest advancement in GP, characterized by the use of neural networks (NNs) – layered architectures inspired by the structure and function of biological neurons. Theoretically, neural networks are universal function approximators (Hornik et al., 1686), capable of modeling any complex, nonlinear genotype–phenotype relationships. Despite their expressive power, DL models have not consistently outperformed simpler regression or ML methods in practice, likely due to challenges such as limited training data, overfitting, and high computational demands (Perez-Enciso and Zingaretti, 2016; Sandhu et al., 2021; Montesinos-Lopez et al., 2021; Jubair et al., 2021; Lourenco et al., 2024).

In the context of GP, the genotype data for a plant typically comprises thousands of single nucleotide polymorphism (SNP) markers. A common challenge is that the number of markers (p) often exceeds the number of samples (n) in the training set (TS), leading to the well-known “large p, small n” problem. This imbalance makes naive linear regression ill-posed and susceptible to overfitting. To address this, classical regression models often incorporate penalization techniques. For example, ridge regression applies an ℓ2 penalty, which shrinks the effects of all markers uniformly toward zero, thereby stabilizing model estimation. In this study, however, we focus on an alternative approach: dimensionality reduction (DR). Instead of regularizing marker effects, DR seeks to project high-dimensional genotype data onto a lower-dimensional subspace that retains the most informative variation. The resulting compressed representation serves as input to downstream prediction models. One intuitive form of DR is feature selection (FS), where a subset of informative features is retained and the rest are discarded. Other DR methods transform the original features into new synthetic variables that summarize relevant patterns in the data.

Computational strategies conceptually related to DR have previously been explored in the GP literature, particularly in animal breeding. Representative examples include PCA GP (Solberg et al., 2006; Long et al., 2010; Tusell et al., 2013; Ødegard et al., 2018; Cuevas et al., 2020; Xavier et al., 2024), genome-wide association study( GWAS)-assisted GP (Spindel et al., 2015, 2016; Veerkamp et al., 2016; Bian and Holland, 2017; Jeong et al., 2020), and haplotype block–based GP (Cuyabano et al., 2014; Li et al., 2021; Ye et al., 2022; Yoosefzadeh-Najafabadi et al., 2022; Weber et al., 2023). However, these approaches differ from ours in important ways. Some were developed primarily to improve computational efficiency rather than predictive accuracy, while others rely on biologically motivated assumptions and domain-specific processing steps, rather than adopting an end-to-end, purely computational framework.

The primary objective of this work is to evaluate whether dimensionality reduction and feature selection can improve soybean yield prediction using a set of elite southern soybean breeding lines. Our evaluation is conducted using breeding data collected by the University of Georgia Soybean Breeding Program. To make the manuscript self-contained and accessible, we provide substantial background material and adopt modern machine-learning terminology and standardized pipeline development practices, with the broader aim of bridging genomic prediction and the computational sciences.

## 2 Materials and Methods

### 2.1 Plant materials

Plant materials included in this study were developed by the University of Georgia Soybean Breeding and Genetics program. Maturity groups of these materials ranged from VI through VIII with all materials derived from improved breeding material and intended for commercial release in the Southeastern United States. In total, 1,512 genetically distinct soybean lines were included, with over 12,000 raw field records collected across environments. The advanced yield trails (AYTs) were conducted at three or four locations within the Southern growing region: Athens, Plains, Tifton in Georgia and Bossier City in Louisiana, with three replicates per location. A randomized complete block design was used for each set which included two commercial checks with similar maturity in the set. Each plot consisted of four rows with a 4.6 m row length, and 76.2 cm row spacing. The planting density was 34.6 seeds/m^2^. The plots in Athens and Plains, GA were end-trimmed to a length of 3.7 m before harvest with only the middle two rows harvested for yield to reduce edge effects (Miller et al., 2023b).

In this study, we constructed two train-test splits to evaluate model performance. In the first split (referred to as the “2022 split”), the training set (TS) includes 1,177 inbred lines evaluated from 2015 to 2022, while the prediction set (PS) includes 335 lines evaluated in 2023 and 2024. In the second split (the “2023 split”), the TS includes 1,344 lines evaluated from 2015 to 2023, and the PS includes 168 lines evaluated in 2024. This split strategy reflects a practical genomic selection scenario, where prediction models are trained on historical data and then applied to newly developed breeding lines in subsequent seasons.

### 2.2 Genotyping

The SoySNP6k iSelect BeadChip array containing 6000 single nucleotide polymorphisms (SNPs) (Song et al., 2020) was utilized for genotyping all materials. SoySNP6k chip was a subset of SoySNP50k (Song et al., 2013), which was developed using 18,000 accessions in the USDA Soybean Germplasm Collection (Song et al., 2020). Following genotyping with SoySNP6k BeadChip, SNP alleles were determined using the Illumina GenomeStudio software v.2.0 with manual corrections based on visualization. The SNP markers were coded as 1, 0, -1, corresponding to the number of reference alleles. SNP markers within the data set with a minor allele frequency of *<*0.06 or *>* 20% missing data were removed, leaving 4104 polymorphic markers for later analysis. Missing SNP marker alleles were imputed using the mean of the allele coding for simplicity. Empirically, we observed that using more advanced imputation software like Beagle (Browning et al., 2018) did not lead to an increase in predictive ability.

### 2.3 Phenotyping and phenotypic data analysis

All plant materials within this study were phenotyped for multiple traits including yield, plant height, lodging, maturity, seed size and seed composition including protein, oil, cysteine (Cys), and methionine (Met) contents, while this study focuses on yield. Plot yield was calculated based on the weight as measured by the combine during harvest and adjusted to a 13% moisture basis. Best linear unbiased prediction (BLUP) values for yield were calculated via linear mixed models, which accounted for relevant effects such as location, year, and genotype effects.

Specifically, the following model was used: y = µ + E + G + E(G) + e

where y denotes the observed phenotypic value, µ is the overall mean, E is the environmental effect (defined as a location-by-year combination), G is the genotypic effect, E(G) represents the genotype-by-environment interaction, and e is the residual error. In this model, E was treated as a fixed effect, while G and E(G) were treated as random effects. Histograms and residual plots were used to assess the distribution and quality of both raw phenotypic values and BLUPs. Severe outliers were identified and removed based on visual inspection and statistical diagnostics. All model fitting and BLUP calculations were performed using the lme4 package (Bates et al., 2015) in the R programming language (R Core Team, 2024).

For each train-test split (Table 1), phenotypic analysis was conducted separately on the training and prediction sets. After model fitting, only the genotypic effect (G) was extracted for each plant line. Due to the nature of BLUP estimation, these values are centered around zero. The resulting G values served as the phenotypic targets for genomic prediction, providing a single trait value per genotype for each split.

**Table 1.** Number of lines in each of the two train-test splits.

| Set | 2022 split | 2023 split |
|---|---|---|
| Training set (TS) | 1177 | 1344 |
| Prediction set (PS) | 335 | 168 |
| Total | 1512 | 1512 |

### 2.4 Genomic prediction (GP) models

Seven GP models were evaluated in this study, spanning three methodological categories: 1) Classical regression, Ridge Regression BLUP (rrBLUP), Extended Genomic BLUP (EGBLUP), and Least Absolute Shrinkage and Selection Operator (LASSO); 2) Statistical ML, Support Vector Regressor (SVR), Random Forest Regressor (RFR), and Gradient Boosting Regressor (GBR); and 3) DL, Multilayer Perceptron (MLP).

For the classical regression models, the implementations of rrBLUP in the rrBLUP package (Endelman, 2011) and EGBLUP in the EMMREML package (Akdemir and Godfrey, 2015) in R, and LASSO in the scikit-learn package (Pedregosa et al., 2011) in Python were used for the data analysis. Whie for the Statistical ML models, the implementations of RFR and GBR in the scikit-learn package (Pedregosa et al., 2011) in Python were used. Although both models offer many hyperparameters, we only tuned via grid search three of them for both: the number of decision trees (n_estimators), the maximum depth of decision trees (max_depth), and the maximum number of features considered for splitting at each node (max_features). All other hyparameters, such as the maximum number of samples used to train each decision tree (max_samples), were set to their default values.

DL is a modern class of computational methods that gained widespread prominence in the 2010s. It is distinguished by the use of deep neural networks (NNs). A typical NN consists of an input layer, an output layer, and one or more intermediate hidden layers through which information is transformed via learned weights and nonlinear activation functions (Fig 1b). There are various neural network architectures tailored to different types of data and tasks (LeCun et al., 2015). The most fundamental architecture, however, is the multilayer perceptron (MLP). This study used the implementation of MLP in the scikit-learn package (Pedregosa et al., 2011) in Python. Neural networks generally involve many hyperparameters, but we only tuned a single hyperparameter: hidden_layer_sizes, which specifies the number of hidden layers and the number of neurons in each layer as a list of integers. All other hyperparameters were manually fixed. In particular, the learning rate (learning_rate) was set to 0.001, the activation function (activation) was set to ‘tanh’, and the optimization algorithm (solver) was set to ‘adam’. These hyperparameters were empirically chosen to achieve reasonable convergence speed and stability on our dataset. Following the usual practice of deep learning, we normalized the features before fitting and applying the autoencoders.

Except for LASSO, each of these models was assessed for its predictive ability under two scenarios: with and without the application of a dimensionality reduction (DR) step prior to prediction. This design allowed us to evaluate the contribution of DR techniques across a diverse set of prediction models. Since LASSO has embedded feature selection capability, it was evaluated without additional DR.

### 2.5 Dimensionality reduction (DR) and feature selection (FS)

DR is a class of techniques used to simplify high-dimensional datasets by reducing the number of input variables. These methods are particularly useful when dealing with data that contains many features, such as genomic, image, or text data, where redundant, irrelevant, or noisy features can hinder model performance, increase computational cost, and lead to overfitting. FS, a specific type of DR methods, identifies and retains a subset of original features based on their relevance to the prediction task. We evaluated four DR/FS techniques in this study: PCA, autoencoder, LASSO-based feature selection, and correlation-based feature selection. The first two are unsupervised (i.e. they only rely on features and do not utilize label information), while the latter two are supervised. These techniques were applied as a preprocessing step, with their outputs used as inputs for downstream genomic prediction (GP) models.

It is worth noting that DR/FS models also contain model parameters that are learned through a fitting process. To ensure fair evaluation, DR/FS fitting must adhere to the same train-test splits (Table 1). That is, when fitting a DR/FS model, one should only expose the training set (TS). The fitted DR model will then be applied to the test features before the GP models are applied. Moreover, some DR/FS models also require hyperparameter specification, such as the number of principal components in PCA. Due to time constraints, we set such hyperparameters manually rather than via grid search. Future work may explore more comprehensive training pipelines that incorporate DR hyperparameter tuning.

#### 2.5.1 Unsupervised dimensionality reduction (DR) and feature selection (FS)

Unsupervised DR/FS aims to compress high-dimensional feature data into lower-dimensional representations that capture the intrinsic structure or patterns in the features, without using training labels during the fitting process. A key advantage of this approach, particularly in the context of GP, is its ability to leverage unphenotyped historical genotypic data. Since the features consist of a predefined set of genomic markers, which remains consistent over time, older or external datasets can be included to improve the training of the DR model. This allows the DR model to continuously benefit from accumulating data, even when trait labels are unavailable.

##### 2.5.1.1 Principal component analysis (PCA)

PCA is a widely used unsupervised DR technique. PCA has been applied in GP in animal and plant breeding (Solberg et al., 2006; Long et al., 2010; Tusell et al., 2013; Ødegard et al., 2018; Cuevas et al., 2020; Xavier et al., 2024). In these studies, PCA was primarily used in combination with regression-based GP methods to enhance the computational efficiency of dense matrix operations without compromising prediction performance, rather than to improve prediction accuracy itself. This study used the implementation of PCA in the scikit-learn package (Pedregosa et al., 2011) in Python. We projected the features onto the first 600 principal components, based on the empirical observation that these components could capture more than 65% of variance of the original features.

##### 2.5.1.2 Autoencoder (AE)

AE is a neural network-based DR technique developed in the era of deep learning. It is built on the intuitive idea that if high-dimensional input data can be effectively compressed into a lower-dimensional representation, then the original input should also be recoverable from this compressed form. A key modification in our design is that we encode each chromosome independently rather than processing the full set of markers at once. This decision is driven by an empirical observation: training a single AE on all 4,104 SNP markers using only about 1,200 samples leads to unstable training and degrades genomic prediction performance. To address this issue, we leveraged the structure of the SoySNP6K array (Song et al., 2020), which distributes markers relatively evenly across 20 chromosomes. By grouping the markers by chromosome, we obtain approximately 200 markers per group and trained a separate AE for each. While the full-dimensional AE was too complex for the sample size, training 20 smaller AEs, each handling a lower-dimensional input, was feasible and effective. Once trained, the encoder for each chromosome was used to compress its respective marker subset. The resulting compressed representations were concatenated to form a single feature vector used for downstream prediction tasks. The overall pipeline is illustrated in Fig. 2.

**Figure 2.**
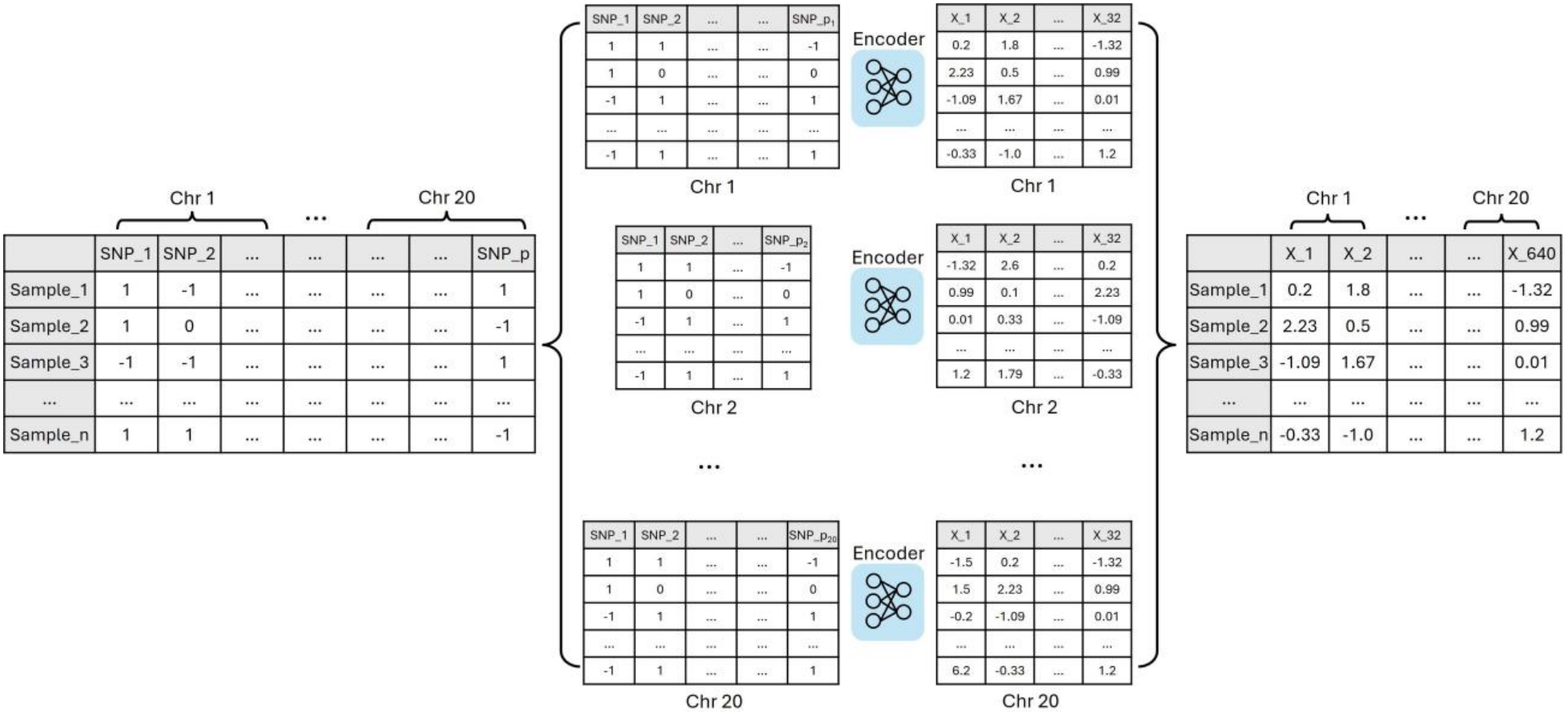
The chromosome-wise encoding process: the original SNP marker matrix is first partitioned by chromosome. For each chromosome, a separate autoencoder is trained, and the encoder component is used to generate latent representations of the markers. These chromosome-level encodings are then concatenated to form the final feature representation of the whole genome.

This study implemented the chromosome-wise AEs using PyTorch (Paszke et al., 2016) with CUDA support for GPU acceleration. For simplicity and consistency, we manually fixed the architecture of each chromosome-wise AE. More precisely, each AE consists of 5 layers: an input layer, an output layer, and 3 hidden layers. Denoted by *p_k_* the number of markers on the *k*-th chromosome, then the *k*-th AE is as follows: 1) the input layer has dimension pk; 2) the first hidden layer is a fully connected layer with dimension pk/2 followed by a dropout operation of dropout rate of 0.2. Dropout is a regularization technique used for deep neural networks to prevent overfitting (Srivastava et al., 2014); 3) the third hidden layer is a simple linear layer with dimension 32. The encoder is composed of the layers up to this point; 4) the fourth hidden layer is a fully connected layer with dimension pk/2; 5) the output layer is a fully connected layer with dimension pk.

The complete architecture is illustrated in Fig. 3. Note that the dropout operation is present in the encoder only, and hence the autoencoder is not exactly symmetrical. We empirically found that this asymmetrical design could strike a balance between convergence speed and generalizability. Also, following the usual practice of deep learning, we normalized the features before fitting and applying the autoencoders. The independent nature of chromosome-wise autoencoders allows them to be trained in parallel. Although we did not implement parallel computing in this study, future work could exploit it to achieve substantial speedup.

**Figure 3.**
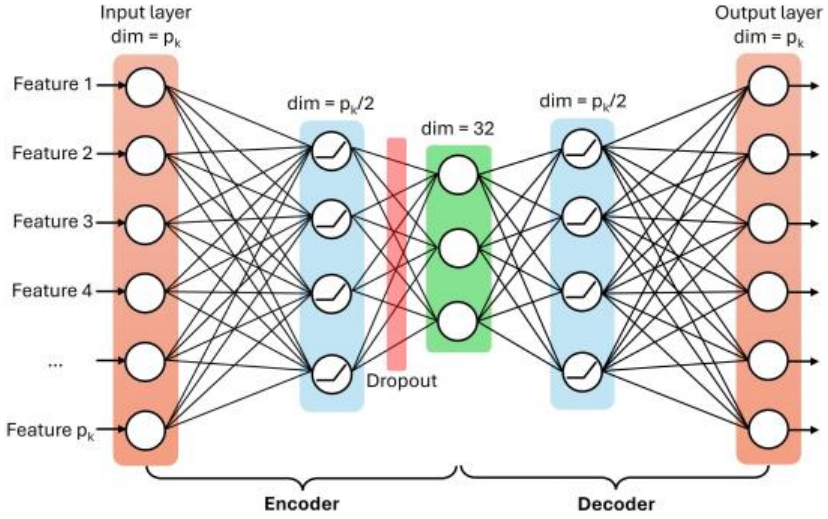
Network architecture of the *k*-th autoencoder: the input and output layers each contain as many neurons as SNP markers on the *k*-th chromosome. The second and fourth hidden layers have *p_k_/*2 neurons, while the third hidden layer contains 32 neurons. The first three layers constitute the encoder, and the last three layers form the decoder.

#### 2.5.2 Supervised dimensionality reduction

Supervised DR aims to compress high-dimensional feature data into lower-dimensional representations that are optimized for a specific prediction task. Unlike unsupervised DR, supervised approaches utilize both input features and their corresponding labels during the fitting process, allowing the model to learn representations that are directly informative for the target outcome. Historically, such methods were used in the early stages of marker-assisted selection and genomic prediction, especially at a time when computer hardware limitations made it impractical to include all available genomic markers in a model. A common strategy involved selecting a subset of informative markers using procedures such as stepwise multiple regression, which iteratively adds or removes features based on their statistical association with the trait of interest (Gimelfarb and Lande, 1664a, b, 1665; Whittaker et al., 2000; Habier et al., 2007). This approach is a classic example of feature selection – a type of DR that retains only the most relevant features and discards the rest. The two supervised DR models used in this study also fall into this category.

Empirically, we observed that these supervised DR methods outperformed the unsupervised ones in terms of prediction performance. However, a limitation of supervised DR/FS is their dependence on labeled training data, which can be costly or time-consuming to collect in practical breeding programs. Moreover, because these methods rely on trait labels, it is more challenging to incorporate historical data for ongoing model refinement over time.

##### 2.5.2.1 LASSO-based feature selection (LASSO-FS)

LASSO (Tibshirani, 1666) is a regularized regression method with estimator 8. It is known to induce sparse solutions in which many coefficients are exactly zero, thereby providing an embedded feature-selection mechanism. However, we empirically observed that LASSO is relatively weak as a standalone genomic prediction model (Table 2). In addition, Lourenco et al. (2024) listed some weaknesses of LASSO when applied in the genomic prediction context, such as the instability of feature selection. We made two key modifications to enhance its utility. First, we decoupled feature selection from prediction, using LASSO solely to select informative markers, while relying on more robust models for downstream prediction. Second, recognizing that LASSO’s feature selection can be unstable, we employ a stability selection strategy by repeatedly running LASSO on different random subsets of the training data and aggregating the results, which is referred as LASSO-FS.

**Table 2.** Test results for two train-test splits. The highest predictive ability within each split is shown in bold font. The standalone LASSO was evaluated without DR.

| Set | Model | No DR | PCA | LASSO-FS | CFS | Encoder |
|---|---|---|---|---|---|---|
| 2022 Split | LASSO | 0.21 | N/A | N/A | N/A | N/A |
|  | rrBLUP | 0.24 | 0.25 | 0.25 | 0.27 | 0.27 |
|  | EGBLUP | 0.26 | 0.26 | 0.28 | **0.31** | 0.27 |
|  | SVR | 0.26 | 0.25 | 0.28 | 0.3 | 0.28 |
|  | RFR | 0.26 | 0.21 | 0.26 | 0.3 | 0.27 |
|  | GBR | 0.25 | 0.15 | 0.26 | 0.3 | 0.24 |
|  | MLP | 0.26 | 0.24 | 0.27 | 0.3 | 0.18 |
| 2023 Split | LASSO | 0.18 | N/A | N/A | N/A | N/A |
|  | rrBLUP | 0.22 | 0.23 | 0.21 | 0.26 | 0.19 |
|  | EGBLUP | 0.18 | 0.19 | 0.28 | 0.31 | 0.22 |
|  | SVR | 0.22 | 0.22 | 0.24 | 0.34 | 0.24 |
|  | RFR | 0.28 | 0.11 | 0.25 | 0.31 | 0.3 |
|  | GBR | 0.18 | 0.16 | 0.23 | 0.22 | 0.21 |
|  | MLP | 0.19 | 0.21 | 0.21 | **0.35** | -0.05 |

Note: No DR = no dimensionality reduction; PCA= principal component analysis; LASSO-FS = LASSO-based feature selection; CFS = correlation-based feature selection

This study implemented LASSO-FS using the scikit-learn package (Pedregosa et al., 2011) in Python. In each iteration, we randomly selected 60% of the training samples to train a LASSO model with regularization hyperparameter α = 0.1. This process was repeated for 500 iterations. These hyperparameters were empirically chosen to achieve reasonable convergence speed and stability on our dataset. After all runs, we retained the features that were selected in more than 10% of the trials. Only these features were used in the downstream prediction tasks.

##### 2.5.2.2 Correlation-based feature selection (CFS)

CFS identifies informative features by evaluating the correlation between the features and the target variable, as well as the correlation between the features themselves. The goal in this study is to select a subset of features that are highly correlated with the target (predictive) but not highly correlated with each other (non-redundant) (Hall, 1666).

This study used the implementation of CFS provided by the SmartCorrelatedSelection API of the Feature-engine package (Galli, 2021) in Python. The algorithm operates in two main steps. First, it partitions the features into groups based on pairwise Pearson correlation: features with correlation greater than a user-defined threshold are considered redundant and grouped together. This step is reminiscent of the construction of linkage disequilibrium (LD)-based haplotype blocks previously used in genomic prediction context (Cuyabano et al., 2014; Li et al., 2021; Ye et al., 2022; Yoosefzadeh-Najafabadi et al., 2022; Weber et al., 2023), though several key differences distinguish our approach, as discussed in Section 5. In the second step, the algorithm uses a prediction model estimator of the user’s choice to select the single feature from each group that yields the best cross-validation performance. During fitting, these operations were performed on the training data only. In our implementation, we set threshold = 0.5 and used ordinary least squares (OLS) linear regression as estimator. For computational efficiency, we used 3-fold cross-validation during the second phase.

### 2.6 Dimensionality reduction (DR)-aided genomic prediction (GP) pipeline development

We outline the overall workflow of our DR-aided GP pipeline. This workflow decouples DR or FS from downstream prediction. First, one of the DR/FS methods PCA, AE, LASSO-FS, or CFS was applied to reduce the dimensionality of the input genomic features. Next, the transformed features were passed to one of the GP models rrBLUP, EGBLUP, RFR, GBR, or MLP for yield prediction. LASSO, when used as a standalone GP method, bypassed the first stage and was applied directly in the prediction stage.

Although both the DR and GP models involve hyperparameters, we manually set the hyperparameters of the DR models for simplicity. The hyperparameters of the GP models, on the other hand, were optimized via grid search using 5-fold cross-validation. The training process proceeded as follows: 1) fit the DR model using the training data and the predefined hyperparameters; 2) transform the training features using the fitted DR model; 3) perform grid search on the GP model using the transformed training features to identify the best hyperparameter configuration based on cross-validation performance measured by Pearson correlation between the true phenotypic values and the predicted values; and 4) retrain the GP model on the full transformed training set using the selected hyperparameters.

For testing, we applied the previously fitted DR model to transform the test features and used the trained GP model with tuned hyperparameters to generate predictions. This complete train-predict workflow is illustrated in Fig. 4. The training of LASSO as a standalone GP method only follows steps (3-4) and no external DR/FS was applied, and the trained model was directly applied to test data. Following usual deep learning practices, we normalized the features before applying any deep learning-based methods, namely autoencoders and MLP.

**Figure 4.**
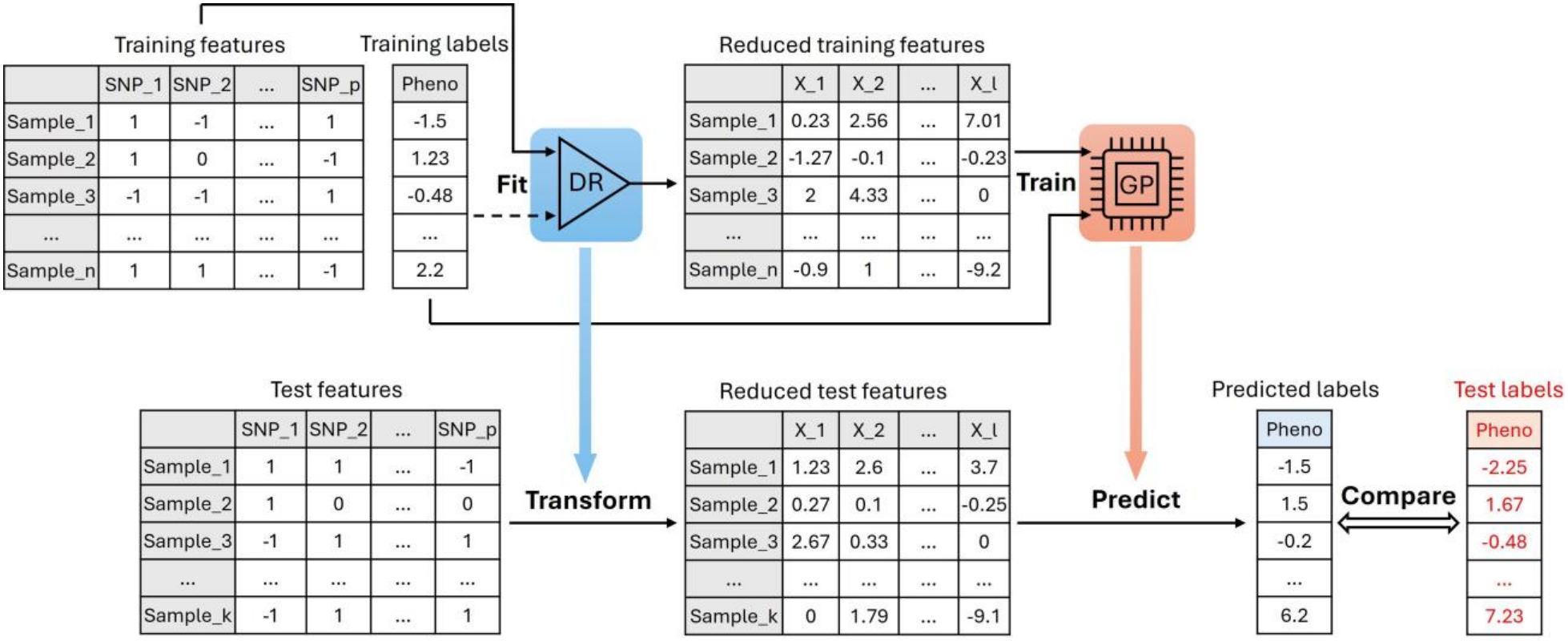
The complete workflow of dimensionality reduction-aided genomic prediction.

### 2.7 Validation methods

All combinations of GP and DR models, as well as GP models without DR/FS and LASSO as a standalone GP method, were trained on the training set (TS) and evaluated for yield prediction performance on the prediction set (PS) using the two train-test splits (Table 1). Although 5-fold cross-validation was performed during training, it was used solely for hyperparameter tuning and is therefore not reported. The baselines included GP without DR/FS and standalone LASSO. Model performance was assessed using predictive ability, which was computed as the Pearson correlation between the observed and the predicted breeding values.

## 3 Results

For each train-test split (Table 1), we report the predictive ability across all combinations of genomic prediction (GP) models and dimensionality reduction (DR)/feature selection (FS) methods, including GP models without DR and LASSO as a standalone prediction model. All experiments were performed on a 64-bit Windows 11 machine equipped with an Intel(R) Core Ultra 7 processor (3.8 GHz, 16 cores, 22 logical processors), 64 GB of RAM, and a NVIDIA GeForce RTX 2050 graphics processing unit (GPU) with 4GB VRAM. The total computation time for all experiments was approximately 100 h.

The test results are summarized in Table 2. Each row corresponds to a GP model combined with different DR models, including GP without DR. The standalone LASSO, which was evaluated without DR, is reported in a separate row. On the 2022 split, the highest predictive ability was 0.31, achieved by combining EGBLUP with CFS. On the 2023 split, the highest predictive ability was 0.35, achieved by combining MLP with CFS. For GP models whose hyperparameters were tuned via grid search with cross validation (Table 3), the resulting hyperparameter configurations are provided in Table 4.

**Table 3.** Summary of tuned hyperparameters of GP models.

| Model | Tuned hyperparameters | Example |
|---|---|---|
| rrBLUP | n/a | n/a |
| EGBLUP | n/a | n/a |
| LASSO | alpha | 0.1 |
| SVR | n/a | n/a |
| RFR | n_estimators, max_depth, max_features | (100, 3, 100) |
| GBR | n_estimators, max_depth, max_features | (100, 3, 100) |
| MLP | hidden_layer_sizes | [256, 32] |

**Table 4.** Hyperparameter configurations produced by grid search for the two train-test splits. The standalone LASSO was evaluated without DR.

| Set | Model | No DR | PCA | LASSO-FS | CFS | Encoder |
|---|---|---|---|---|---|---|
| 2022 Split | LASSO<br>(alpha) | 0.08 | N/A | N/A | N/A | N/A |
|  | RFR<br>(n_estimators, max_depth, max_features) | (100, 3, 400) | (100, 3, 100) | (400, 4, 100) | (100, 4, 200) | (400, 4, 100) |
|  | GBR<br>(n_estimators, max_depth, max_features) | (200, 3, 100) | (400, 3, 400) | (100, 3, 400) | (100, 4, 200) | (200, 3, 200) |
|  | MLP<br>(hidden_layer_sizes) | [256, 128, 16] | [256, 128, 16] | [256, 128, 16] | [256, 32] | [128] |
| 2023 Split | LASSO<br>(alpha) | 0.1 | n/a | n/a | n/a | n/a |
|  | RFR<br>(n_estimators, max_depth, max_features) | (400, 3, 400) | (400, 4, 400) | (200, 4, 100) | (100, 3, 100) | (200, 4, 200) |
|  | GBR<br>(n_estimators, max_depth, max_features) | (100, 3, 100) | (400, 4, 400) | (100, 3, 200) | (100, 3, 100) | (400, 4, 200) |
|  | MLP<br>(hidden_layer_sizes) | [256, 128, 16] | [128] | [256, 32] | [256, 128, 16] | [256, 128, 16] |

The results indicate that DR has a positive impact on soybean GP predictive ability in both evaluation scenarios. Across both train-test splits (Table 1) and all six GP models evaluated (except for standalone LASSO), certain DR methods improved prediction performance. The comparison between GP without DR performance (dark blue) and their best performance when combined with a DR method (orange) is illustrated in Fig. 5. For each GP model, only the best-performing DR combination is displayed. Notably, on the 2022 split, the greatest improvement was achieved by combining GBR with CFS (from 0.25 to 0.3, around 20%). On the 2023 split, the greatest improvement was achieved by combining MLP with CFS (from 0.16 to 0.35, around 84%).

**Figure 5.**
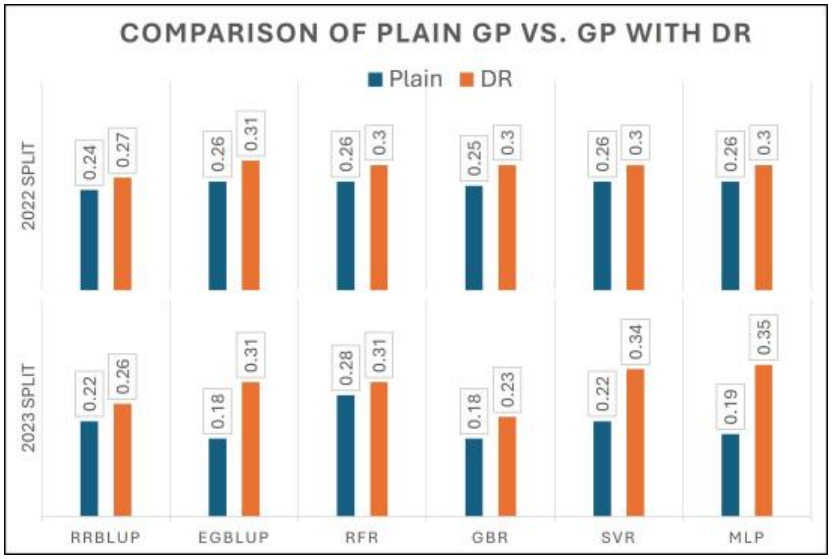
Comparison of naive GP (dark blue) vs GP combined with the top-performing DR (orange) method on the two train-test splits.

### 3.1 Comparison of genomic prediction (GP) models

The base GP models exhibited varying levels of prediction performance in our experiments. On the 2022 split, standalone LASSO gave the worst predictive ability (0.21), while the other base GP models showed similar performance (0.24 -0.26). In contrast, the 2023 split revealed greater disparities among the base GP models. RFR delivered the highest predictive ability (0.28), while standalone LASSO, EGBLUP, and GBR performed the worst (0.18). Overall, RFR and SVR achieved superior performance and reasonable stability on both splits. Standalone LASSO remained one of the worst base models on both splits, even though it has embedded feature selection ability.

Regarding computational efficiency, we observed notable differences across GP models. On a PC with 64 GB RAM, standalone LASSO, RFR and GBR typically completed training in a few seconds. rrBLUP was approximately 5 to 10 times slower, SVR was 20 to 50 times slower, and EGBLUP was the slowest – roughly 100 to 300 times slower than standalone LASSO, RFR and GBR.

### 3.2 Comparison of dimensionality reduction (DR) models

The DR models also exhibited notable differences in performance and stability. PCA, being an unsupervised DR method, did not improve prediction performance in general, but for the regression-based GP models, rrBLUP and EGBLUP, using PCA also did not degrade performance, which is consistent with previous results (Long et al., 2010; Ødegard et al., 2018). However, for machine learning-based methods, performing PCA worsened predictive ability, such as from 0.28 to 0.11 for RFR on the 2023 split.

LASSO-FS and CFS, both being supervised FS methods, consistently improved performance for almost all GP models on both splits. In particular, the highest predictive abilities on both splits were achieved by combining CFS with a GP model. Their superior performance may be partially attributed to their access to training labels during the feature selection process. AE modestly improved performance for some GP models on both splits but performed poorly when used with MLP. This suggests the risk of instability when both the DR method and the GP model were deep learning-based. Notably, on the 2023 split, AE combined with MLP led to a predictive ability below zero.

Computational efficiency varied across DR methods. On a PC with 64 GB RAM, PCA (with 600 components) required only a few seconds, while LASSO-FS and CFS with the predefined hyperparameters completed in around 4 minutes. AE with the predefined architecture was the slowest, taking between 5 and 10 min, although we believe that parallel computing could substantially reduce this time cost.

Overall, we recommend using classical regression models as reliable baselines, complemented by statistical machine learning models such as RFR and SVR. When combined with LASSO-FS and CFS for dimensionality reduction, these approaches yielded the best prediction performance in this study. Future work may explore further exploration of AE using public unphenotyped genotypic data to make it a more powerful DR method.

## 4 Discussion

### 4.1 Connections between correlation-based feature selection (CFS) and existing strategies

In this study, CFS emerged as the most effective DR method, consistently improving performance for almost all GP models and achieving the highest predictive abilities on both train-test splits. In this subsection, we compare CFS with some existing GP-augmentation strategies and provide empirical insights into its effectiveness.

As described above, our implementation of CFS consists of two steps. First, SNP markers are partitioned into groups based on pairwise correlations. Second, within each group, the marker most strongly correlated with the target trait is selected. The first step of CFS resembles the linkage disequilibrium (LD)-based haplotype block construction, a quality control strategy previously explored in GP (Cuyabano et al., 2014; Li et al., 2021; Ye et al., 2022; Yoosefzadeh-Najafabadi et al., 2022; Weber et al., 2023). However, several key differences distinguish CFS from this technique. First, haplotype blocks are typically constructed chromosome-wise, hence markers located on different chromosomes are never grouped together regardless of their correlation. In contrast, CFS is purely computational and does not impose such a constraint. In addition, haplotype-based approaches replace individual SNPs with haplotype genotypes, whose dimensionality may not necessarily be lower than that of the original marker set. CFS, however, selects a single representative SNP from each correlated group, thereby guaranteeing dimensionality reduction. This selection of individual SNPs is consistent with the chromosome-agnostic nature of CFS: if two markers are highly correlated, they are redundant as input features, regardless of their chromosomal locations. Finally, haplotype block construction is unsupervised and independent of training labels, whereas CFS relies on label information when selecting representative markers.

CFS can also be compared to GWAS-aided GP (Spindel et al., 2015, 2016; Veerkamp et al., 2016; Bian and Holland, 2017; Jeong et al., 2020), which performs GP using markers identified as significant in GWAS. It is well known that selecting markers purely by association can hinder prediction performance. To address this issue, previous studies have proposed strategies such as distance-based binning to avoid overrepresentation of linked markers (Spindel et al., 2015, 2016; Bian and Holland, 2017) and recursive marker selection procedures (Veerkamp et al., 2016; Jeong et al., 2020). In this context, the effectiveness of CFS likely stems from its integration of key advantages of both LD-aware strategies and GWAS-aided GP within an efficient, biology-agnostic framework.

### 4.2 Investigation of markers selected by feature selection (FS) models

Since the FS–based methods, LASSO-FS and CFS, retain a subset of the original features, plant geneticists may be interested in examining the selected features, or at least their distribution across chromosomes. Although this is not the primary focus of our study, we report the distributions of the retained features across the chromosomes from the LASSO-FS and CFS models trained on the respective training sets of the two splits in Table 5 for future reference. As shown in Table 5, both LASSO-FS and CFS exhibit a degree of consistency in the features selected across the two splits. The linkage map and marker distribution through CFS were displayed in Fig. 6.

**Figure 6.**
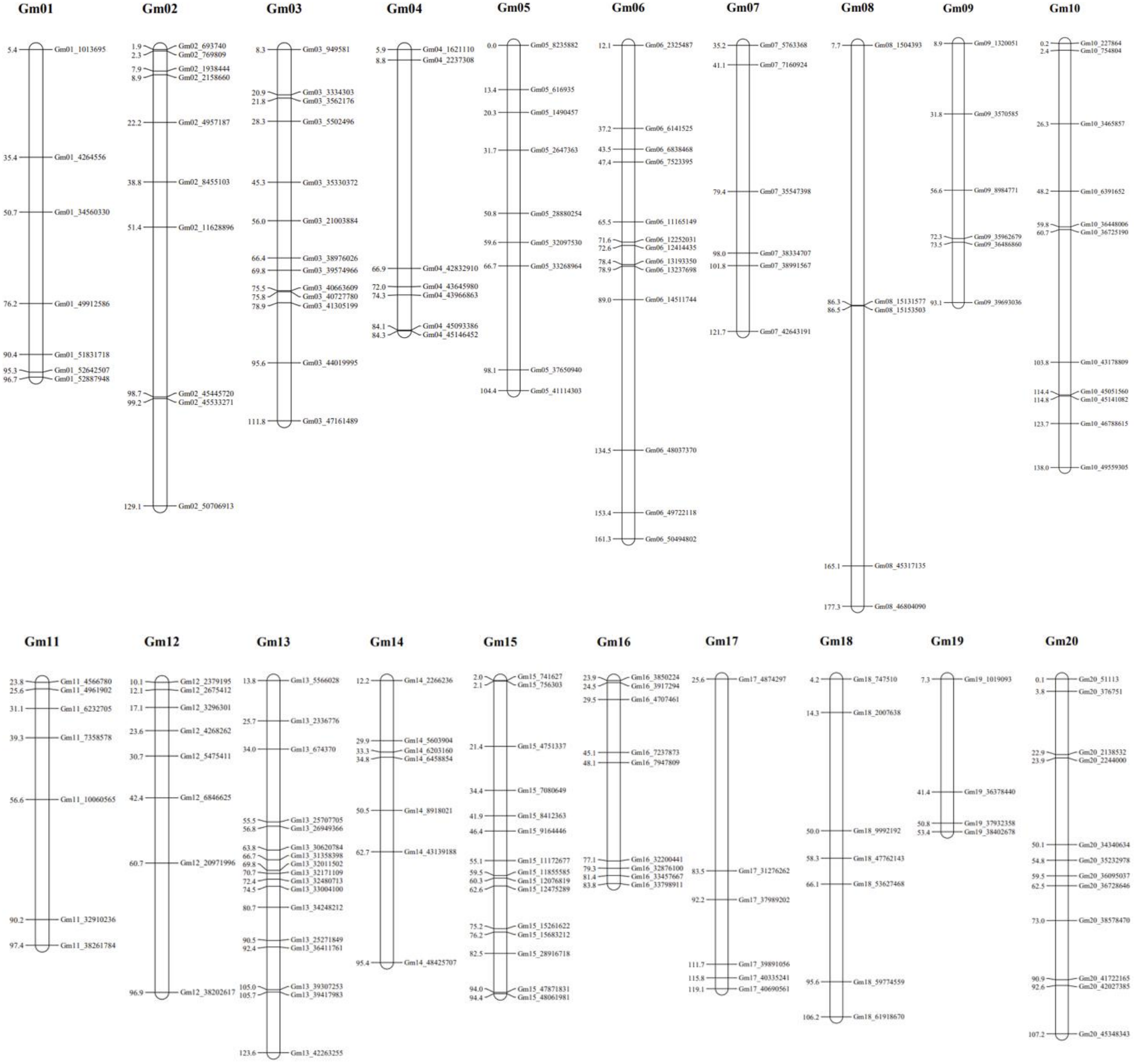
Soybean linkage map and marker distribution with the markers selected through correlation-based feature selection (CFS) across chromosomes.

**Table 5.** Distribution of selected markers.

| Chromosome | Lasso-FS |  |  | CFS |  |  |
|  | 2022 split | 2023 split | Common | 2022 split | 2023 split | Common |
|---|---|---|---|---|---|---|
| 1 | 11 | 14 | 9 | 39 | 39 | 29 |
| 2 | 9 | 6 | 6 | 60 | 59 | 38 |
| 3 | 17 | 16 | 15 | 49 | 50 | 42 |
| 4 | 8 | 11 | 8 | 33 | 33 | 21 |
| 5 | 8 | 8 | 7 | 43 | 42 | 29 |
| 6 | 10 | 10 | 9 | 46 | 46 | 31 |
| 7 | 5 | 4 | 4 | 33 | 34 | 21 |
| 8 | 6 | 6 | 3 | 45 | 46 | 29 |
| 9 | 5 | 4 | 2 | 35 | 34 | 22 |
| 10 | 15 | 17 | 13 | 37 | 35 | 25 |
| 11 | 11 | 10 | 10 | 39 | 41 | 24 |
| 12 | 10 | 8 | 7 | 37 | 36 | 26 |
| 13 | 19 | 14 | 10 | 69 | 69 | 50 |
| 14 | 10 | 13 | 9 | 46 | 46 | 33 |
| 15 | 9 | 9 | 9 | 39 | 38 | 25 |
| 16 | 10 | 9 | 9 | 28 | 28 | 19 |
| 17 | 11 | 10 | 8 | 40 | 39 | 31 |
| 18 | 7 | 7 | 5 | 64 | 66 | 50 |
| 19 | 5 | 4 | 3 | 34 | 36 | 20 |
| 20 | 12 | 8 | 8 | 45 | 44 | 27 |
| Total | 198 | 188 | 154 | 861 | 861 | 592 |

Moreover, although LASSO-FS generally selects fewer features than CFS, our internal analysis revealed substantial overlap: approximately 60% of the features chosen by LASSO-FS were also selected by CFS. A more detailed investigation of the selected features, in particular their distributions within the chromosomes and their functional roles will be presented in an ongoing study.

### 4.3 Future work on autoencoder (AE)

Although AE yield only modest improvements in predictive ability compared with LASSO-FS or CFS (Table 2), the results are more encouraging than discouraging, given that AE is an unsupervised dimensionality reduction method that does not rely on training labels. Its utility could be further enhanced through more comprehensive pretraining on large collections of unphenotyped genotypes, such as those available in the SoyBase database.

Moreover, we only explored a basic autoencoder architecture (Fig. 3) and a simple training workflow. Future work could incorporate more advanced architectures, such as attention-based models capable of capturing long-range dependencies within genotype sequences (Vaswani et al., 2017; Devlin et al., 2018; Ji et al., 2021), and more sophisticated training strategies to develop more powerful encoders for soybean SNP sequences.

### 4.4 Limitations and future directions

A limitation of this study is that all experiments were conducted using elite soybean breeding materials from a single breeding program. Although the proposed dimensionality reduction framework consistently improved prediction accuracy across two independent train–test scenarios, the generality of these findings to other soybean populations, breeding programs, crops, or traits remains to be established. In addition, the dimensionality reduction methods were evaluated using manually selected hyperparameters rather than comprehensive hyperparameter optimization. Future work will evaluate the proposed framework across multiple species and breeding populations, investigate additional dimensionality reduction techniques, and explore automated optimization of both feature engineering and genomic prediction models.

## 5 Conclusion

With the growing availability of high-dimensional genomic data, genomic selection and genomic prediction (GP), have emerged as a powerful tool in modern plant breeding, enabling data-driven decisions that can accelerate genetic gain. Recently, the integration of advanced computational methods, such as machine learning and deep learning, has expanded the GP toolkit. However, the role of dimensionality reduction (DR) in enhancing prediction performance remains underexplored in many applied studies.

In this work, we systematically evaluated a pipeline that decouples DR from prediction, combining various DR techniques (e.g., PCA, autoencoders, LASSO feature selection, and correlation-based feature selection) with a suite of predictive models (e.g. rrBLUP, EGBLUP, random forests, gradient boosting, and neural networks). Through extensive experiments on real soybean yield data, we demonstrated that appropriate DR could improve predictive ability when integrated into a structured GP workflow. In conclusion, this study demonstrates that dimensionality reduction and feature selection can substantially improve soybean genomic prediction within a breeding program. These findings highlight feature engineering as a promising strategy for soybean breeding and motivate future validation across additional breeding populations, breeding programs, and crop species.

## 8 Data availability

The source code used for this study can be found in the following GitHub repository: https://github.com/uga-soybeans/dim_reduction_gp. All other data will be made available upon reasonable request to the corresponding author.

## 9 Author contributions statement

SL, VDV, and ZL conceived the study and developed the methodology. SL conducted the experiments. SL and VDV analyzed the results. KR, TL, BL, and ZL supervised the research, and ZL acquired the funding. SL, VDV, and BL drafted the original manuscript. KR, TL, BL, and ZL reviewed and edited the manuscript. All authors reviewed the final manuscript.

## 10 Acknowledgments

The authors would like to thank Dr. Qijian Song, Beltsville Agricultural Research Station, USDA-ARS, Beltsville, MD for genotyping work. Thanks also go to staff and graduate students at the University of Georgia Soybean Breeding and Genetics Lab for their technical support.

## Abbreviations

AE: autoencoder
AYT: advanced yield trails
BayesB: Bayesian B
BLUP: best linear unbiased prediction
CFS: correlation-based feature selection
DL: deep learning
DR: dimensionality reduction
EGBLUP: extended genomic best linear unbiased prediction
FS: feature selection
GBLUP: genomic best linear unbiased prediction
GBR: gradient boosting regressor
GP: genomic prediction
GS: genomic selection
MAS: marker-assisted selection
ML: machine learning
LASSO: least absolute shrinkage and selection operator
NN: neural network
PCA: principal component analysis
PS: prediction set
RFR: random forest regressor
rrBLUP: ridge regression best linear unbiased prediction
SNP: single nucleotide polymorphism
SVR: support vector regressor
TS: training set.

### 11 Key Messages

- Dimensionality reduction and feature selection improves soybean genomic prediction ability.
- Correlation-based feature selection produced the strongest and most consistent performance.
- Feature engineering provides a practical enhancement for soybean breeding pipelines.

